# Opposite contributions of ventral and dorsal visual pathway to perceptual filling-in

**DOI:** 10.64898/2026.12.15.774196

**Authors:** Anna Razafindrahaba, Kenshu Koiso, Vincent van de Ven, Federico de Martino, Peter de Weerd, Mark J. Roberts

**Affiliations:** Department of Cognitive Neuroscience, Faculty of Psychology and Neuroscience, Maastricht University, Maastricht, the Netherlands

## Abstract

Troxler filling-in refers to the illusory replacement of a figure by its background while fixating a point away from the figure. Many studies have emphasised the role of early visual cortex to filling-in, but the possible contribution of higher visual areas is relatively unexplored. To elucidate the role of higher-order areas, we manipulated the features of the background to match properties of shape-sensitive or motion-sensitive higher visual areas. These backgrounds were expected to modulate the strength of neural responses in these areas and their feedback influence on early visual cortex thereby modulating perceptual filling-in. In a sample of *N=70* participants, filling-in was enhanced relative to the standard stimulus (earlier onset time, larger total filling-in time and longer filling-in episodes) when the background’s line-elements were arranged to form shapes. Filling-in was reduced (later onset time, smaller total filling-in time and shorter filling-in episodes) when the texture’s line-elements showed either simple (translational) or complex (optic flow) coherent motion. Our results support a contribution of higher visual areas to filling-in, with opposite contributions of ventral and dorsal visual pathways.

**Highlights:**

- Filling-in involves contributions from higher-level visual areas.
- Dorsal and ventral streams show opposing contributions to perceptual filling-in.
- Opposing dorsal and ventral contributions can be revealed by stream-specific texture stimuli.

## Introduction

Perceptual filling-in occurs when the visual system interpolates missing information across regions in the visual field where that information is physically absent. A well-known example is the Troxler effect, in which a blank figure on a homogenous or textured background fades from perception after stabilization on the retina (Troxler, 1804). During normal viewing, the fading of figures and their replacement with the surrounding background occurs after some seconds of steady fixation. The delay in experiencing filling-in has been proposed to be related to the adaptation of the neural representation of the figure boundary, after which horizontal connections in low-level visual cortex (Chavane et al., 2022; Gilbert & Wiesel, 1989) and/or feedback from higher visual areas (Chen et al., 2021; Dennett, 1992; Devinck & Knoblauch, 2019; Lamme et al., 1998; Marquardt et al., 2020; Mendola et al., 2006) facilitate the interpolation of background information into the region representing the figure (Gerrits & Vendrik, 1970; Walls, 1954). In this two-stage model, perceptual filling-in in the Troxler paradigm can be seen as a competition between the strength of a figure’s boundaries and its background, whereby stronger neural responses to the figure’s boundary delay filling-in and stronger representation of the background facilitate filling-in. To explore the contribution of the representation of the background in higher cortical areas, we used background textures designed to activate specific high-level areas, with the aim to manipulate the strength of the background representation, and thereby to modulate perceptual filling-in.

Using a Troxler paradigm, De Weerd et al. (1995) found correlates of texture filling-in in early visual cortical areas. Similarly, psychophysical (Caputo, 1998; Davey et al., 1998; De Weerd et al., 1998; Koiso et al., 2025; Razafindrahaba et al., 2026; Sakaguchi, 2001) and imaging (Hsieh & Tse, 2010; Meng et al., 2005; Sasaki & Watanabe, 2004) filling-in studies have found contributions of low-level areas to filling-in. Higher level ventral and dorsal stream areas appear to be involved in other forms of perceptual filling in. For example, Lateral Occipital Complex (LOC) activation has been associated surface filling-in (Chen et al., 2018, 2020, 2021; Stanley & Rubin, 2003) and with contour completion (Mendola et al., 1999; Wokke et al. 2013; Pak et al., 2020) in Kanisza figures, and with object completion (Lerner et al., 2002). In the dorsal stream, studies in non-human primates and humans have shown correlates of motion perceptual filling-in in MT and MST. For example, both areas show preferential activation by biological motion, a form of perceptual filling-in in which body shapes are recognised by motion cues at the joints (Garcia et al., 2012; Grèzes et al., 2001; Vaina et al., 2001). Both areas also show correlates of apparent motion, another form of perceptual filling-in in which the brain generates a continuous motion percept from discontinuous visual input (Churchland et al., 2007; Goebel et al., 1998; Liu et al., 2004; Mikami et al., 1986; Mikami, 1991; Muckli et al., 2002, 2005; Newsome et al., 1986). Muckli et al. (2005) demonstrated that this motion-related information is fed back to early visual cortex, contributing to apparent motion-related activity observed in V1. Thus, dorsal stream areas appear to complete motion information based on local dynamic cues in a manner that is similar to the completion of contours and surfaces based on local static cues in ventral stream areas. These regions may also contribute to Troxler filling-in, either directly, or indirectly by feedback from these areas to filling-in processes in low-level areas.

Prior research on Troxler filling-in has predominantly employed figure or background stimuli consisting of monochromatic dynamic or static textures (De Weerd et al., 1998; Ramachandran & Gregory, 1991; Spillmann & Kurtenbach, 1992), or of homogenous regions defined by color or luminance differences (Krauskopf, 1963; Sasaki & Watanabe, 2004; Shimojo et al., 2001). Textures (Ramachandran & Gregory, 1991; Spillmann & Kurtenbach, 1992) and to a lesser extent homogenous stimuli (Devinck & Knoblauch, 2019; Komatsu, 2006; Lamme et al., 1998; Mendola et al., 2006) produce reliable responses in low-level visual cortex but lack higher order features that might activate higher level areas. To test the role of the dorsal and ventral streams, we adjusted the background texture to create either shape elements that shifted randomly between frames, or randomly arranged line elements that shifted coherently to produce flow fields of coherent motion. As a control stimulus, the background line elements were arranged and shifted randomly to produce a texture with the identical low-level features, but with no higher-order shape or motion features. We expected that ventral stream areas, such as LOC would respond more strongly to the shape texture than to the simple line texture, while dorsal stream areas, such as MT or MST/V6, would respond more strongly to coherent motion. We reasoned that backgrounds expected to activate higher-level areas in the dorsal or ventral stream might facilitate perceptual filling-in compared to backgrounds that lack higher-order features.

## Material and methods

### Participants

Participants with normal or corrected-to-normal vision were recruited from the second-year Psychology Bachelor program at Maastricht University. Participants with a history of neurological and psychiatric disorders were excluded from participating in the experiments. Eighty-two healthy adults took part in the present study. Participants signed informed consent forms and were rewarded with study credits for participation. The Ethics Review Committee Psychology and Neuroscience (ERCPN) provided ethics approval in accordance with the declaration of Helsinki. Following preliminary analysis, 12 of the 82 participants were considered as showing no filling-in, as they showed a mean total filling-in per trial of less than 0.5s per trial, and were excluded, yielding a final sample of 70 participants (59 females, 8 males, 3 third gender/prefer not to say, mean age 20.8 years, SD=1.1) for the behavioural dataset. For the analysis of eye-tracking data (microsaccade rates), 9 of the 70 participants were excluded due to incomplete eye-tracking data, yielding 61 participants for the eye-tracking analysis.

The target number of participants was estimated via a power analysis using G-Power3 (Faul et al., 2007), based on a 1×4 within-subjects ANOVA corresponding to the main hypothesis of the study. Reaching a main effect of power of 0.8 and a medium size effect of 0.25 required 34 participants for the factor ‘stimulus type’. To be able to test for potential hemifield difference in perceptual filling-in, we planned to present the figure to the left or to the right of fixation in two separate groups of 34 valid datasets. Because among the 12 participants that were excluded from the original 82, 7 had been assigned to the ‘left’ condition, and 5 to the ‘right condition’, our final sample of 70 participants was composed of 34 in the ‘left’ condition, and 36 in the ‘right’ condition.

### Apparatus and stimuli

Participants were seated with their head in a chin-and-head rest at a fixed distance of 55 cm away from the computer monitor (field of view of size 531.4 x 298.8 mm, resolution 1920 x 1080 pixels, refresh rate 60Hz). The stimulus was sized 51.57° x 30.4° and was composed of a peripheral grey square shape embedded in a dynamic texture field. The grey square had a size of 2.5° x 2.5° and was equi-luminant to the mean luminance of the texture (2 cd/m^2). It was placed 13.77° to the left or right from the fixation spot on the horizontal meridian, yielding two stimulus presentation conditions (left versus right hemifield) counterbalanced between participants. The fixation spot at the centre of the screen consisted of a white spot of 0.14° in diameter surrounded by a green annulus with a thickness of 0.21°.

We tested four texture conditions; a control texture of randomly arranged lines, a texture that contained shapes, a texture that contained coherent translation motion and a texture that contained optic flow motion (Figure 1B). In the control condition (CTL), a dynamic line texture was used in which each frame consisted of 50% vertical and 50% horizontal white bars sized 0.8° x 0.09° (28 x 3 pixels) distributed over a black background. The arrangement of the white lines was random although non-overlapping. To construct the dynamic line texture background, we compiled a sample of 100 line texture versions from which we selected in a pseudo-random order (avoiding immediate repetitions of the same texture frame) to construct a sequence of frames that was played at 30Hz. For the shape (SH) stimulus condition, the same bars as used in the line texture were re-arranged into non-overlapping squares but were otherwise identical to those used in the control condition. As done for the dynamic line texture, 100 textures with square elements were presented in pseudo-random order refreshing at 30Hz to produce a random dynamic background texture made of small squares. For the coherent motion (CM) stimulus condition, the texture frames were similar to those used in the control (CTL) stimulus condition, but the frames were constructed and ordered to induce a percept in which each line element moved smoothly at a rate of 10.38°/sec. Among all line elements, 50% moved horizontally to the right and 50% to the left. Line elements that reached the edge of the display were immediately replaced along the opposite edge, such that the total number of elements was constant. For the optic flow (OF) stimulus condition, we used the same line elements, but arranged them more densely at the centre of the screen (around the fixation point), without avoiding overlap. To create a perception of optic flow, elements were moved along radial trajectories towards the periphery, with speed increasing with eccentricity by a factor of 1.05. Elements that reached the edge of the screen were immediate replaced at a random location. Additionally, to increase the perception of optic flow, and of the grey figure being an empty region in the optic flow field, the grey square was adjusted into a trapezoid. Participants performed an additional task at the start of the session in which they adjusted the square into a trapezoid during the presentation of the optic flow background. They were instructed to adjust the standard square shape into a trapezoid shape that maximized their impression of the shape matching the 3D perspective induced by the optic flow fields. In this transformation, the trapezoid shapes maintained the total surface area of the 2.5° x 2.5° square.

**Figure 1:**
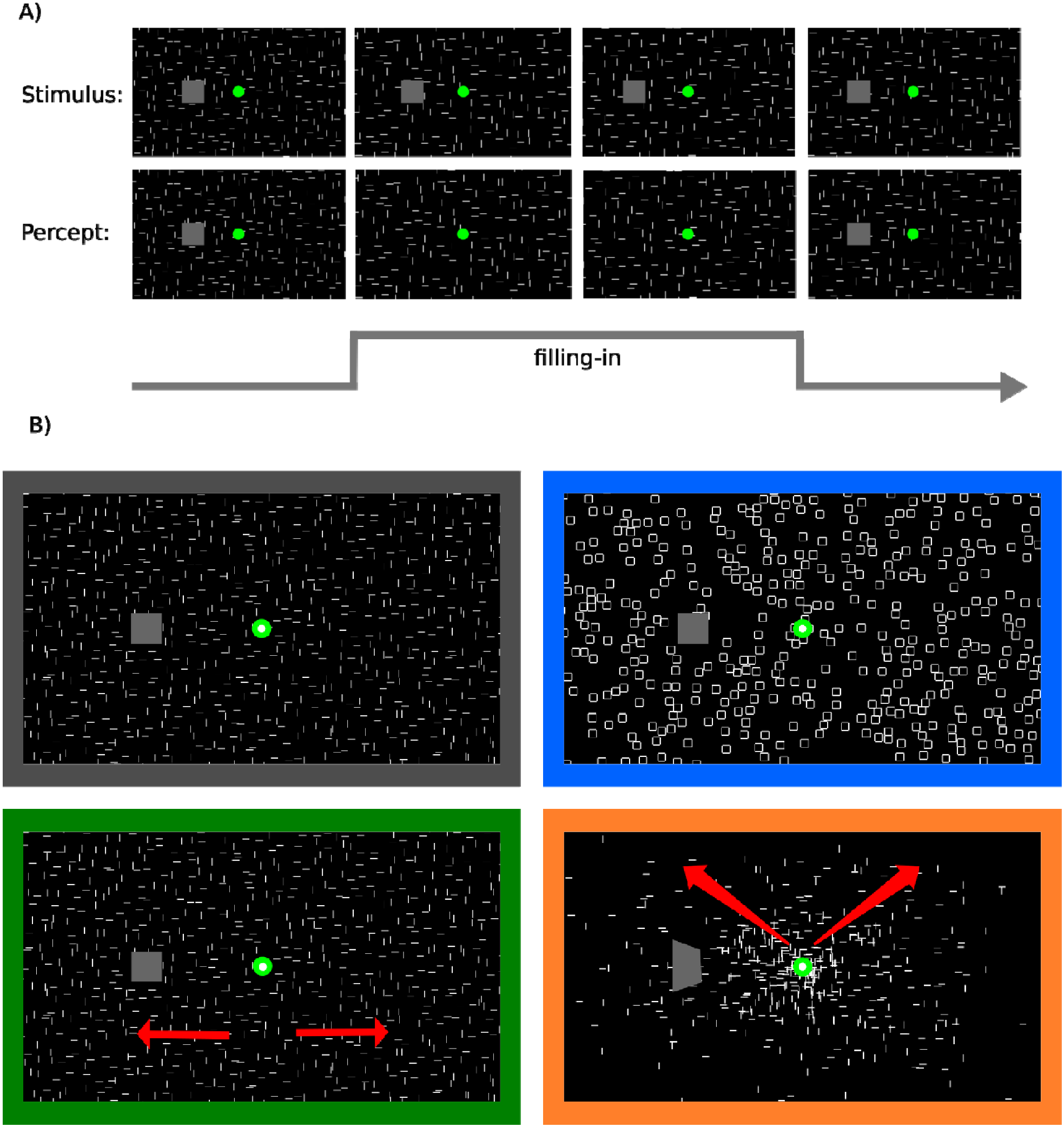
Experimental stimuli and behavioural reports of perceptual filling-in. **(A)** Comparison between physical stimulus and perceived stimulus during filling-in. Top row: physical stimulus – Middle row: perceived stimulus by participant while the peripheral grey figure has disappeared and is replaced by background texture field – Bottom row: time course of a participant behaviourally reporting filling-in. **(B)** Four stimulus conditions (modified for visualisation). Red arrows indicate motion direction. Coloured frames corresponding to colour coding used in later figures.

### Experimental procedure

#### Perceptual Filling-in task

During filling-in trials, participants were instructed to maintain fixation on the fixation spot and indicate complete filling-in of the grey square by the surrounding texture by pressing and holding the spacebar on the keyboard for the entire duration of the filling-in episode. Participants carried out 128 trials, of which 32 trials were presented for each of the 4 stimulus conditions, which were pseudo-randomly interleaved to avoid consecutive repetitions of a condition. Each trial lasted 25s with an inter-stimulus interval of 2s. The trials were arranged in 4 blocks of 32 trials. Participants could take breaks between each block.

#### Eye-data recording

Gaze position was recorded using the ViewPoint eye-tracker (Arrington Research, Scottsdale, AZ) and the ViewPoint software version 2.9.5.128 at 225.4Hz. Prior to the beginning of the recording, we performed calibration using the inbuilt 16-points calibration procedure. At the beginning and halfway through each block of 32 trials, additional recalibration was performed using 5 fixation locations where participants reported maintaining fixation on individual spots until their disappearance after 1s of presentation (Blignaut et al., 2014).

### Data analysis

### Quantification of perceptual filling-in behaviour

Our analysis started by computing the proportion of filling-in reports over all participants per timepoint across the trial. From this raw measure, four further behavioural measures were extracted to quantify filling-in behaviour: filling-in onset, total filling-in duration per trial, filling-in episode duration, and filling-in episode count. The former two measures permitted a coarse understanding of filling-in behaviour by computing respectively the average onset time of the first filling-in episode, and the average total duration of filling-in per trial. The latter two measures permitted understanding to what extent the total filling-in duration was due to many short filling-in episodes or few long episodes. The filling-in episode duration was calculated by averaging the durations from all filling-in reports, while the filling-in episode count quantified the mean number of filling-in episode per trial.

### Statistical tools

To assess whether distributions in the data were unimodal or multimodal, we employed a multi-method approach. This approach consisted of (1) conventional peak detection in the histogram distributions using *find_peaks* from the library *scipy.signal*, (2) kernel density estimation to reduce bin placement sensitivity using *gaussian_kde* from the library *scipy.signal,* and (3) bootstrap validation (n=1000 resamples) to verify peak consistency across samples. Distributions were classified as multimodal only when multiple peaks were consistently identified across both kernel density estimation and bootstrap validation.

We used the *numpy* and *scipy* libraries (Python 3.8) to calculate mean, standard deviation, median, and interquartile range. We used scipy.stats, pingouin and statsmodels libraries (Python 3.8) for statistical analysis yielding an uncorrected two-tailed significance threshold alpha=0.05.

We used a Wilcoxon signed-rank test for within-participant comparisons since a Shapiro-Wilk test indicated a violation of normality and Levene’s test indicated equal variances for paired distributions. For within-participant comparisons with more than two levels within a factor, we used the Friedman test as a non-parametric alternative to repeated-measures ANOVA, with Wilcoxon signed-rank tests accompanied by Holm-Bonferroni correction as post-hoc tests. We used Mann-Whitney-Wilcoxon U tests for between-group comparisons following violation of the normality assumption. Non-significant differences of this test were further assessed using Bayes factors with a default Cauchy prior with scale 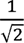 provided by (Van Doorn et al., 2020). To test for evidence supporting the null-hypothesis, we employed Jeffrey’s scale, in which values below 1/3 indicate moderate to strong support for the null-hypothesis, and values between 1/3 and 1 point indicate ‘anecdotal’ support (Jeffreys, 1998).

To investigate the temporal dynamics of filling-in through the trial, we compared the observed time course for each stimulus condition by employing a cluster-based permutation test to correct for multiple comparisons. In this cluster-based permutation test, we started by assessing the significance of differences between the four conditions using a Friedman test. We then extracted the sum of the F-statistics of each continuous cluster of significant differences. The significance of these clusters was compared with a null distribution based on 1000 permutations with randomly shuffled condition labels for the time courses. For each iteration, we did the same analysis and extracted the highest summed F-value of a cluster. We constructed a null distribution using these 1000 F values and compared the sum of F-statistics of each cluster from the original comparison against the 95% threshold to assess significance. Only clusters with a sum of F-statistics higher than the 95% threshold of the null distribution were considered significant.

#### Eye-data processing

We used MATLAB R2023a to process eye-data. Eye movement data were epoched into trials using trial triggers, matched to their stimulus condition and downsampled to 100Hz to reduce computing power. We then used the Engbert and Kliegl (2003) microsaccade (MS) detection algorithm using a velocity threshold criterion of 3 standard deviation above median velocity. As a preliminary analysis, we assessed the temporal dynamics of microsaccade rate across the whole trial. To evaluate the overall trend in microsaccade rate across the trial, we performed a linear regression over time. The significance of the regression was evaluated using the model’s p value. We followed this up with analysis focusing on 10s epochs centred on filling-in onsets. To investigate microsaccade rate variations correlated with filling-in onsets, we compared the observed time course with a null distribution created using randomly shuffled filling-in onset times and MS onset times between trials. We determined the significance of the difference between the observed and null distribution time-courses using cluster-based permutation tests and T-statistics, similar to the method described in the preceding section.

## Results

### Sample analysis

The analysis included 70 participants, who each had completed 128 trials that presented the stimulus for 30s. Averaging across trials and participants, the mean total filling-in duration per trial per participant (Figure 2A, white bars) was 16.51s (SD=4.94) and the mean filling-in onset per participant (Figure 2B) was 4.85s (SD=2.57). The mean duration of a filling-in episode (Figure 2C) was 11.24s (SD=5.59), and the mean number of filling-in episodes (Figure 2D) was 1.75 episodes per trial (SD=0.74). Figure 2 shows a skewed distribution for total filling-in and a Gaussian distribution for filling-in onset. Distribution modality assessment revealed no evidence for a multimodal distribution for any of the four measures.

**Figure 2:**
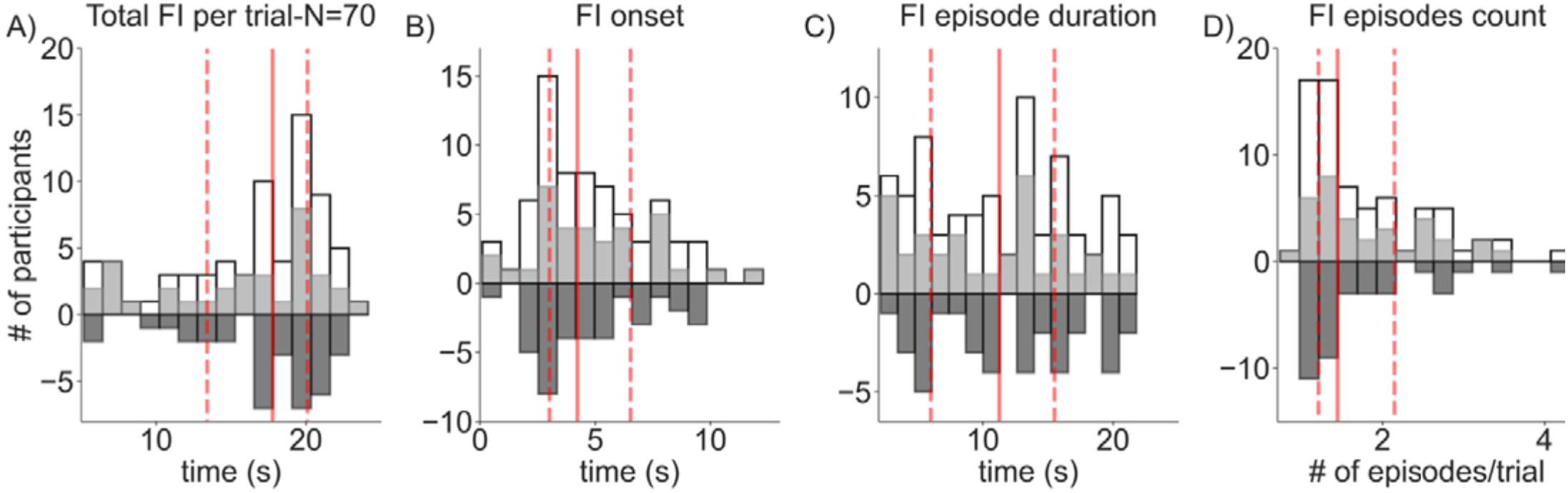
Filling-in behaviour for all participants (N=70) and split into ‘left’ and ‘right’ hemifield presentation groups. White histogram: Filling-in behaviour in all participants. Gray-level histograms: Filling-in for the ‘left ‘group (N=34, dark gray) and ‘right’ group (N=36, light gray) hemifield presentation. Vertical lines show the first quantile (red dashed), median (red line) and third quartile (red dashed) of the full sample. Histograms show respectively **(A)** Total filling-in duration per trial **(B)** Filling-in onset time **(C)** Filling-in episode duration **(D)** Filling-in episode count per trial.

Participants were randomly assigned to two groups, with one group (N=34) with the figure presented on the left and the other (N=36) on the right (Fig 2, dark grey and light grey bars respectively). We found no significant difference for any of the four behavioural measures: (total filling-in duration per trial, Mann-Whitney U-test: U=524, p=0.30; ‘left’ group M=17.26s, SD=4.32; ‘right’ group M=15.73s, SD=5.43; filling-in onset, U=671.0, p=0.49; ‘left’ group M=4.70s, SD=4.32; ‘right’ group M=5.00s, SD=2.70; filling-in episode duration, U=519.0, p=0.28; ‘left’ group M=11.97s, SD=5.52; ‘right’ group M=10.48s, SD=5.52; filling-in episode count, U=691.5, p=0.35; ‘left’ group M=1.71, SD=0.78; ‘right’ group M=1.79, SD=0.70). The Bayes factor indicated ‘anecdotal’ evidence for the null hypothesis for the behavioural measures total filling-in duration per trial (=0.39), filling-in episode duration (=0.41) and filling-in episode count (=0.38), and ‘moderate’ evidence for the null hypothesis for the behavioural measure filling-in onset (=0.28). We found this sufficient to conclude that there was no statistical support for different filling-in behaviour between left and right hemifield presentation, which allowed us to combine the two groups for the analyses described next.

### Opposite contributions of dorsal and ventral visual pathways

Starting from the standard, dynamic background texture in which each frame consisted of randomly placed line elements, we created three additional stimulus conditions devised to preferentially activate different higher-order cortical areas. In the Shape condition (SH), we arranged line elements to generate squares with random location shifts to target LOC activation. In the Coherent Motion condition (CM) we assigned simple coherent motion to the line elements to target MT activation. Finally, in the Optic Flow condition (OF), we used the line elements to generate optic flow to target MST/V6 activation. Perceptual filling-in in these conditions was compared to filling-in in the control condition (CTL), in which the texture background consisted of randomly shifting lines to optimally activate lower-level visual areas while limiting the contributions of higher-level areas.

To investigate the effect of stimulus type on perceptual filling-in, we compared all 4 background conditions (32 trials per condition). Figure 3A shows the cumulative filling-in rate over time for all stimulus conditions. The filling-in rate increased more strongly over time in the SH condition compared to the other stimulus conditions, whereas the filling-in rate appeared to increase more slowly for the CM and OF conditions. To assess the significance of the differences over time, we performed a non-parametric one-way ANOVA for repeated measures (Friedman’s test) at each timepoint, with multiple comparisons corrected for by a cluster-based permutation test. This analysis revealed one cluster (black horizontal bar) for the majority of the trial, indicating a statistically significant difference between four the background conditions (Figure 3A).

**Figure 3:**
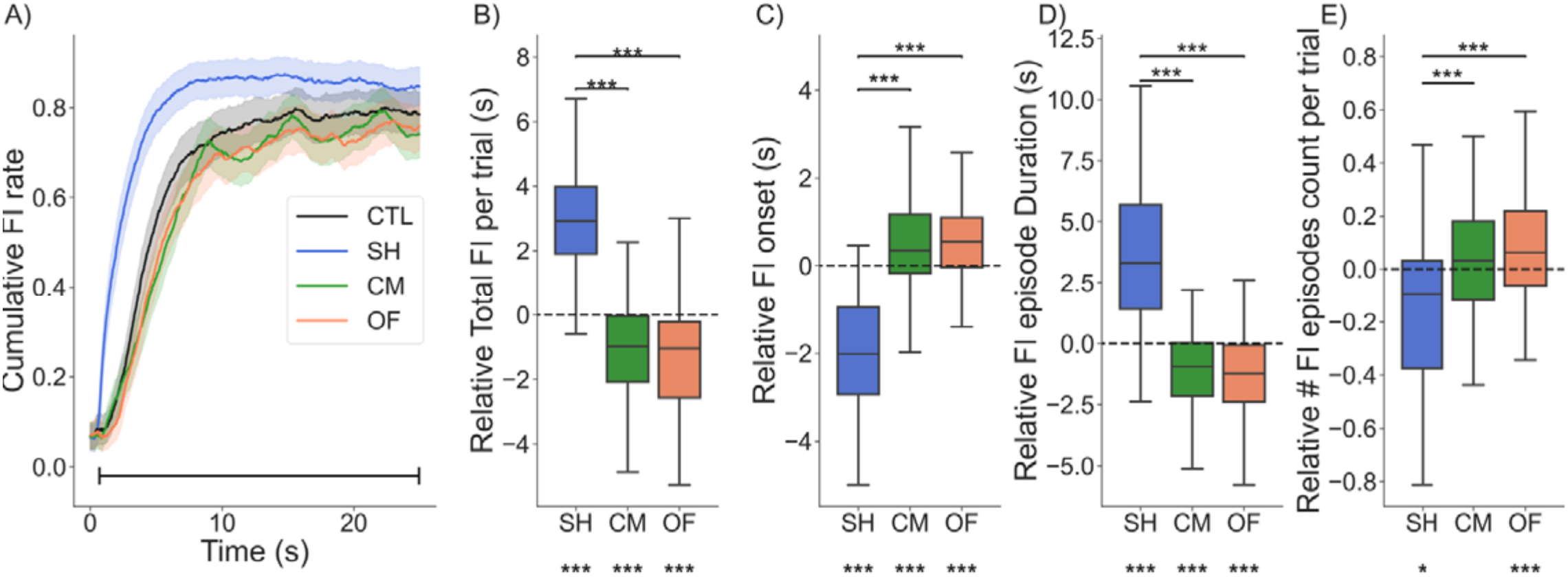
Differences in filling-in between conditions. **(A)** Filling-in rate across time for all 4 background orientations (black: Control stimulus (CTL), blue: Shape stimulus (SH), green: Coherent Motion stimulus (CM), orange: Optic Flow stimulus (OF)). Significant clusters are indicated by the solid line at the bottom. Data are represented as mean SEM **(B)** Boxplots showing distribution of total filling-in per trial relative to CTRL condition. Asterisks below X-axis labels indicate the level of statistical differences (*<0.05 **<0.01 ***<0.001) between experimental and control conditions. Boxes show 25^th^, 50^th^ and 75^th^ percentile, whiskers show the rest of the distribution. Asterisks on top show pairwise significant differences between conditions. **(C)** Filling-in onset times relative to CTRL condition, conventions as in B. **(D)** Filling-in episode duration relative to CTRL condition, conventions as in B. **(E)** Filling-in episodes count per trial relative to CTRL condition, conventions as in B.

To investigate the effect of stimulus type on the four behavioural measures while accounting for inter-individual differences, we subtracted the participant’s response in the control (CTL) condition from their responses in the three experimental conditions. Figure 3B shows more total filling-in per trial for the SH condition and less total filling-in per trial for conditions CM and OF relative to the control condition. These differences were statistically significant (signed-rank Wilcoxon test, W=26, p<0.001, r=-7.12 for SH; W=448, p<0.001, r=-4.65 for CM; W=339, p<0.001, r=-5.29 for OF; Figure 3B see asterisks below the abscissa) with a mean within-participant difference of 3.28s (SD=2.53) for the SH condition, −1.13s (SD=1.89) for the CM condition, and −1.31s (SD=1.75) for the OF condition. Furthermore, a Friedman test revealed a significant difference between the three conditions (χ^2^=85.63, p<0.001). Post-hoc tests revealed statistically significant differences between the pair SH and CM and the pair SH and OF (corrected p<0.001) but not for the pair CM and OF (corrected p=0.21, see asterisks on top of Figure 3B).

Figure 3C shows an earlier filling-in onset for the SH condition compared to the control condition (mean difference=-2.07s, SD=1.53, W=39, p<0.001, r=-7.04; Figure 3C bottom statistics indicated respectively) and a later onset for the CM and OF conditions (mean difference=0.61s, SD=1.50, signed-rank Wilcoxon test: W=674, p<0.001, r=-3.33; mean difference=0.69s, SD=1.17, W=475, p<0.001, r=-4.49 for CM and OF respectively). Friedman’s test revealed a significant difference between the three conditions (χ^2^=79.80, p<0.001) with post-hoc tests revealing statistically significant differences between the SH and CM conditions and between SH and OF conditions (corrected p<0.001) but not between CM and OF (corrected p=0.64, see asterisks on top of Figure 3C).

Earlier and more total filling-in could be driven by more individual episodes of filling-in or by longer episodes (or by both), which would indicate filling-in being either more likely, or more stable, respectively. To investigate this, we calculated the number and duration of filling-in episodes separately. Figure 3D shows longer filling-in episodes for the SH condition and shorter filling-in episodes for the CM and OF conditions compared to the control condition. The difference was statistically significant (signed-rank Wilcoxon test, W=65, p<0.001, r=-6.89 for SH; W=476, p<0.001, r=-4.49 for CM; W=424, p<0.001, r=-4.79 for OF; Figure 3D bottom statistics indicated respectively) with a mean within-participant difference of 3.58s (SD=2.92) for the SH condition, −1.06s (SD=2.18) for the CM condition, and −1.35s (SD=2.09) for the OF condition. Friedman’s test revealed a statistically significant difference between the three conditions (χ^2^=78.97, p<0.001) and the post-hoc tests revealed statistically significant differences between the pair SH and CM and the pair SH and OF (corrected p<0.001) but not for the pair CM and OF (corrected p=0.23, see asterisks on top of Figure 3D).

Figure 3E shows less filling-in episodes per trial for condition SH compared to the control condition and more filling-in episodes per trial for conditions CM and MT. The difference was statistically significant (signed-rank Wilcoxon test, W=640, p<0.001, r=-3.53 for SH; W=801.5, p=0.01, r=-2.58 for OF; Figure 3E bottom statistics indicated respectively) with a mean within-participant difference of −0.15s (SD=1.24) for the SH condition, and 0.09s (SD=1.28) for the OF condition. The difference for the CM condition was not significant (W=989.5, p=0.14, r=-1.48) with a mean within-participant difference of 0.02s (SD=1.24) for the CM condition. The Friedman test between the three conditions revealed a statistically significant difference (=4432, p<0.001) and the post-hoc tests revealed statistically significant differences between the pair SH and CM and the pair SH and OF (corrected p<0.001) but not for the pair CM and OF (corrected p=0.17, see asterisks on top of Figure 3E).

Taken together, these results suggest that filling-in was enhanced with a background of shapes targeting LOC activation, with filling in occurring earlier and for longer, albeit fewer, episodes. In contrast, filling-in was reduced with a background of moving texture, targeting MT or MST/V6 activation, characterized by later onset and shorter episodes. The results showed no overall difference in filling-in between the two conditions recruiting the motion processing stream (CM and OF), despite differences in the complexity of motion used in these conditions, but a large difference between the motion conditions (CM and OF) and the shape condition (SH), suggesting opposite contributions of the ventral and dorsal streams.

### Microsaccades do not explain differences in behavioural results

We considered the possibility that the difference in filling-in we observed could be accounted for by differences in eye movements (microsaccades) between the conditions. For example, the motion conditions might have elicited a higher microsaccade rate, which may have suppressed filling-in in those conditions compared to the control or the shape condition. Therefore, we examined the average microsaccade rate across entire trials (Figure 4A), and surrounding filling-in onset (Figure 4B).

**Figure 4:**
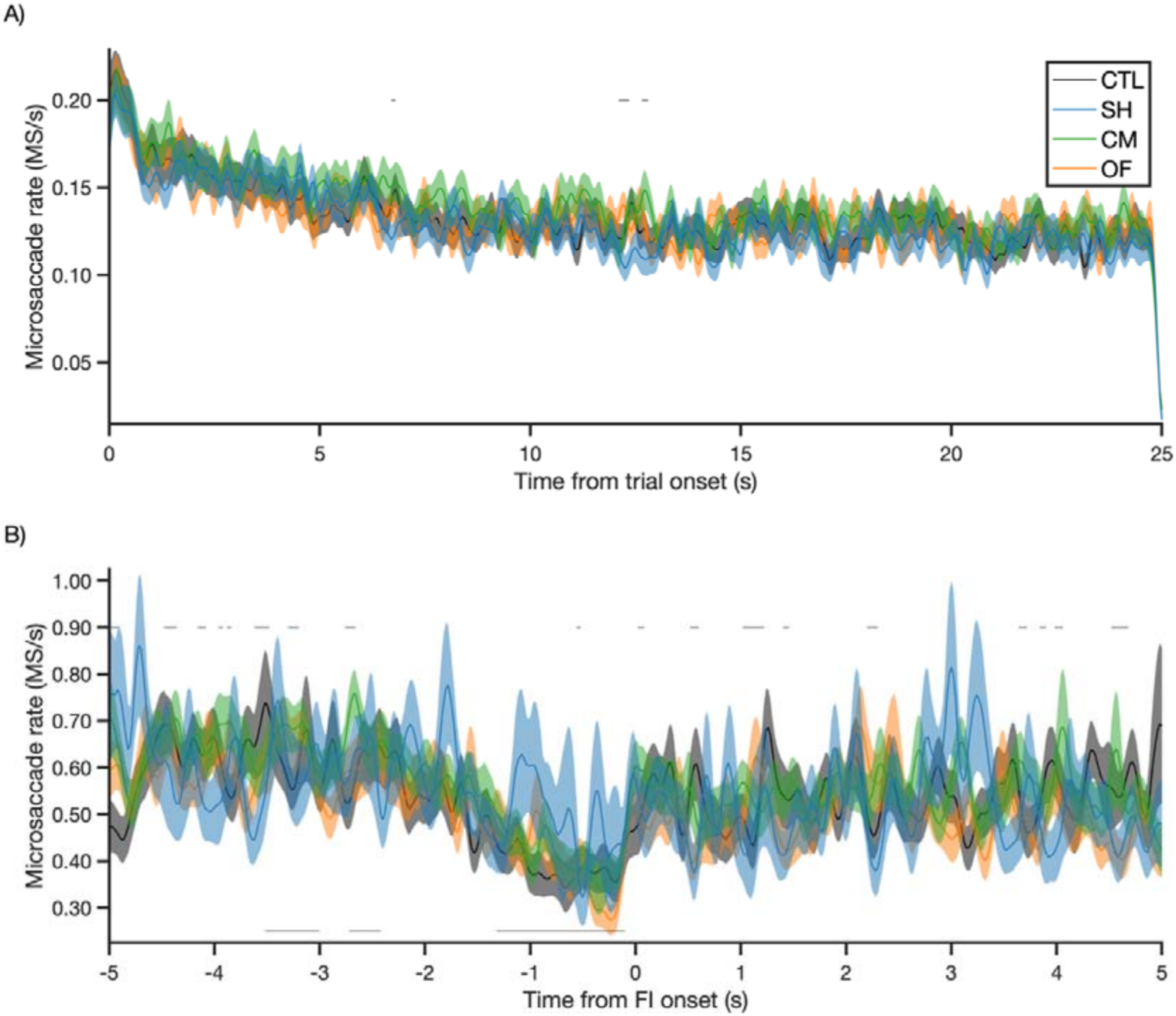
Microsaccade rate locked onto trial onset and filling-in onset for the control condition (CTL, black), the shape texture-element condition (SH, blue), the coherent motion condition (CM, green), and the optic flow condition (OF, orange). Black clusters at the top of the figure panels indicate clusters of significant differences between the 4 conditions **(A)** Microsaccade rate locked to trial onset. **(B)** Microsaccade rate locked to filling-in onset. Black clusters at the bottom of the figure panels indicate clusters of significant differences between the average time course and the null distribution.

Figure 4A shows that the mean microsaccade rate was consistent across the trial with large overlap in microsaccade rate among the four conditions. We performed time-resolved comparisons between the four stimulus conditions using a Friedman’s test across all timepoints. After cluster-based correction for multiple comparisons (see Methods), only a few short (<0.3s) significant clusters remained (shown by the black horizontal bars at the top of figure 4A), indicating almost no significant differences between microsaccade rate across conditions. Similarly, there were only very short clusters (<0.22s; see horizontal bars at the top of figure 4B) of significant differences in microsaccade rate between the four conditions in the five seconds before and after filling-in onset (Figure 4B). Since there was virtually no evidence for differences in eye movement behaviour between stimulus conditions, these results indicate that the differences in filling-in behaviour cannot be attributed to differences in eye movements

In addition, Figure 4B replicates previous reports (Troncoso et al., 2008) of a significant reduction in microsaccade rate (against the null distribution, see Methods) in the period leading up to the filling-in episode (shown by the black horizontal bar at the top of figure 4B). This is in line with the proposal that microsaccades prevent filling-in (Troncoso et al., 2008).

## Discussion

The two-stage model of Troxler perceptual filling-in proposes an adaptation of the figure boundary followed by a rapid interpolation of the background information into the region representing the figure (Gerrits et al., 1966; Gerrits & Vendrik, 1970; Gove et al., 1995; Spillmann & De Weerd, 2003), which may be supported by long-range horizontal connections in early visual cortex (Chavane et al., 2022; Gilbert & Wiesel, 1989) and/or feedback from higher visual areas (Chen et al., 2021; Dennett, 1992; Devinck & Knoblauch, 2019; Lamme et al., 1998; Marquardt et al., 2020; Mendola et al., 2006). In the Troxler paradigm, continuous fixation of a peripherally presented figure is thought to lead to weakening boundary representations, which might permit more rapid filling-in of the figure when the neural activity generated by the surrounding background is stronger. Following this reasoning, we designed dynamic background textures showing square elements and motion flow fields designed to activate high-level ventral (LOC) or dorsal (MT/MST/V6) areas, respectively. Because of the hypothesized stronger neural representation of the newly designed backgrounds, and documented contributions of LOC, MT and MST to the interpolation of information where it is physically absent (Chen et al., 2021; Churchland et al., 2007; Liu et al., 2004; Muckli et al., 2005; Newsome et al., 1986; Stanley & Rubin, 2003), we had speculated that stronger perceptual filling-in would occur with the newly designed background textures compared to a matched control dynamic texture background composed of random line elements. In line with this expectation, we found that a dynamic texture background composed of square elements, designed to activate LOC, facilitated perceptual filling-in compared to the control line texture background. However, contrary to our expectation, we found that dynamic texture backgrounds showing translating motion and expanding optic flow fields, designed to activate MT/MST/V6, suppressed perceptual filling-in compared the control line texture background. These results indicate differential contributions of high-level ventral and dorsal areas to perceptual filling-in.

An analysis of gaze fixation behaviour demonstrated that these differences in the strength of filling-in were not due to differences in the rate of microsaccades between the four background textures. Furthermore, we replicated Troncoso et al.’s (2008) finding of a reduction in microsaccade frequency preceding perceptual filling-in, in line with suggestions that microsaccades prevent filling-in (Martinez-Conde et al., 2006; McCamy et al., 2012). This reduction was statistically indistinguishable among the four background conditions.

The conclusion that can be drawn from our data, that higher-level ventral areas contribute to filling-in, amends the current understanding of the mechanism of perceptual filling-in. Previous literature has suggested that perceptual filling-in arises from an interaction between surface and boundary representations in low-level visual areas (Gove et al., 1995; Grossberg & Mingolla, 1985; Grossberg & Pessoa, 1998). For example, previous psychophysical research has shown that the timing and spatial properties of filling-in matched the cortical characteristics of low-level visual areas (Caputo, 1998; Davey et al., 1998) and that filling-in is modulated by the receptive field size and orientation-tuning properties of early visual cortex (De Weerd et al., 1998; Koiso et al., 2025; Razafindrahaba et al., 2026). In addition, neuroimaging (Hsieh & Tse, 2010; Meng et al., 2005; Sasaki & Watanabe, 2004; Weil et al., 2007) and electrophysiology (De Weerd et al., 1995; Huang & Paradiso, 2008; Komatsu et al., 2000) studies have reported neural correlates of surface filling-in in low-level visual cortex across filled-in phantoms, colour/brightness filling-in, the Troxler paradigm and blind-spot filling-in. Instead, our results support models proposing an interplay between processes driven by lateral connectivity in early visual cortex and feedback contributions from higher-level cortical areas (Lamme, 1995; Rao & Ballard, 1999; Zhaoping, 2005; Zhou et al., 2000). Feedback could contribute in multiple ways to perceptual filling-in. It could provide a permissive signal following the adaptation of boundary representations, initiating the neural interpolation of surface feature through the retinotopic representation of the figure in low-level retinotopic cortex (Dennett, 1992; Grossberg & Hong, 2006; Grossberg & Mingolla, 1985; Grossberg & Pessoa, 1998; Marquardt et al., 2020; Pessoa et al., 1995). On the other hand, feedback could also play a direct role in the neural lateral spreading of background-related information into the figure representation (Angelucci et al., 2002; Lamme, 1999; Roelfsema et al., 2002; Zipser et al., 1996).

Filling-in can be seen as in line with predictive coding (Lamme, 1995; Rao & Ballard, 1999) in the sense that after boundary adaptation and the resulting new layout of surfaces in the visual scene, the blank figure becomes a sensory error that is subjected to a new prediction. The prediction in this view corresponds to the interpolation of the background information through the retinotopic region physically occupied by the figure. In general, ventral stream areas contribute to boundary completion (Mendola et al., 1999; Pak et al., 2020; Wokke et al., 2012), boundary ownership (Franken & Reynolds, 2021; Zhou et al., 2000), figure-ground segregation (Bushnell et al., 2011; Merigan, 1996; Supèr & Lamme, 2007; Wokke et al., 2012, 2014), surface filling-in (Chen et al., 2018, 2020, 2021; Stanley & Rubin, 2003), and object completion (Chen et al., 2021; Lerner et al., 2002; Tang et al., 2014), which are all functions that make a role of these areas in perceptual filling-in plausible. Indeed, perceptual filling-in can be considered the consequence of a re-assignment of boundary ownership and a re-interpretation of the visual scene following boundary adaptation, whereby the background is interpolated across the region physically occupied by the figure.

We had expected that the engagement of dorsal stream areas, through the use of simple motion or more complex optic flow fields, would also facilitate perceptual filling-in, but we found the contrary. Our expectation was motivated by evidence showing that area MT uses motion features to define boundaries and to perform figure-ground segregation (Marcar et al., 1995), which suggests that this area may also play a role in reorganizing the visual scene once boundary representations have failed. This is also supported by studies demonstrating that MT and MST interpolate motion information based on local motion cues in biological motion (Garcia et al., 2012; Grèzes et al., 2001; Vaina et al., 2001) and apparent motion paradigms (Goebel et al., 1998; Mikami, 1991; Muckli, 2002; Muckli et al., 2005). However, the sensitivity of MT to motion-defined contours and figures may, to a large extent, be inherited from V2 (Marcar et al., 2000) and V4 (Mysore et al., 2006), which show similar responses to motion-defined figures and boundaries. Therefore, the main function of dorsal stream areas, including MT, MST and V6, is likely not to use motion to define figures and grounds, but instead to use visual motion to derive information about self-motion (Cardin et al., 2012; Fan et al., 2015; Pitzalis et al., 2013). Notably, because the stimuli we used conveyed full-field motion, MT neurons with receptive fields specialized in local motion-based segmentation may have been disengaged (Born & Tootell, 1992; Pack et al., 2005). Therefore, in both of our motion conditions (translation and optic flow), dorsal stream areas might have operated predominantly in a mode of extracting self-motion from global motion, at the cost of potential contributions to neural processes in low-level areas such as V1 or V2 contributing to perceptual filling-in.

A lack of dorsal stream contributions to perceptual filling-in, however, is insufficient to explain our data, since they show a decrease in the strength of perceptual filling-in for the two motion conditions compared to the control. The dorsal and the ventral streams are tightly coupled by elaborate anatomical connectivity (Felleman & Van Essen, 1991; Liu et al., 2004; Marois et al., 2000; Mishkin et al., 1983; Ungerleider & Haxby, 1994; Van Essen et al., 1992) and generally function together during normal visual perception. Nevertheless, under certain conditions, the two streams can interact competitively. Some studies have reported that changes in the motion of a stimulus, including for example a change in the rotation direction, can hinder performance in an object recognition task (Liu et al., 2004; Liu & Cooper, 2003; Stone, 1999; Yantis & Nakama, 1998). Similarly, Rees and colleagues showed reduced motion processing during a high load linguistic reading task (Rees et al., 1997). These experiments indicate that when neural resources are limited by high task demands, processing in one stream is prioritized over processing in the other. It is possible that the Troxler filling-in paradigm is a context in which the ventral stream is prioritized. We speculate that the dorsal stream uses information in the motion fields primarily to derive estimates of self-motion, while the ventral stream uses this information to perform local reinterpretation of surface segmentation during perceptual filling-in and that these processes negatively interact. This reasoning might apply to both the translation and the expansion flow fields we have used as background in our stimuli, as in both conditions perceptual filling-in was equally suppressed.

The present psychophysical data show differential effects of different dynamic texture backgrounds on perceptual filling-in in a Troxler paradigm. The results suggest that high-level ventral areas provide top-down contributions that facilitate perceptual filling-in, whereas higher-level dorsal stream areas, when activated, suppress perceptual filling-in. These data are in line with more localized operations underlying surface and object perception in ventral stream areas, and more global operations underlying extraction of self-motion in dorsal stream areas. Our data have interesting implications about the role of feedback and recurrent processing in perceptual filling-in that can be tested in future fMRI and TMS research.

## Resource availability

### Lead contact

Requests for further information and resources should be directed to, and will be fulfilled by, the lead contact, Anna Razafindrahaba.

## Materials availability

This study did not generate new unique reagents.

## Data and code availability

All data will be deposited at Mendeley data and will be publicly available at doi: 10.17632/4jnfhyr6jy.1 as of the date of publication.

All original code will be deposited at zenodo and will be publicly available at https://doi.org/10.5281/zenodo.23780604 as of the date of publication.

Any additional information required to reanalyze the data reported in this paper is available from the lead contact upon request.

## Acknowledgements

This work is supported by NWO SSH Open Competition grant 406.21.GO.044

## Authors contribution

Conceptualization – P.d.W, M.J.R., A.R.

Data curation – M.J.R., A.R.

Formal analysis – M.J.R., A.R.

Funding acquisition – P.d.W

Investigation – P.d.W Methodology – P.d.W, M.J.R,

Project administration – P.d.W, M.J.R,

Resources– P.d.W, M.J.R,

Software – M.J.R., A.R.

Supervision – P.d.W, M.J.R,

Validation – N/A

Visualization – P.d.W, M.J.R., A.R.

Writing – original draft – A.R.

Writing – review & editing – K.K, F. de M, V.van de V., P.d.W, M.J.R., A.R.

## References

Angelucci, A., Levitt, J. B., Walton, E. J. S., Hupé, J.-M., Bullier, J., & Lund, J. S. (2002). Circuits for Local and Global Signal Integration in Primary Visual Cortex. The Journal of Neuroscience, 22(19), 8633–8646. 10.1523/JNEUROSCI.22-19-08633.2002

Blignaut, P., Holmqvist, K., Nyström, M., & Dewhurst, R. (2014). Improving the Accuracy of Video-Based Eye Tracking in Real Time through Post-Calibration Regression. In M. Horsley, M. Eliot, B. A. Knight, & R. Reilly (Eds), Current Trends in Eye Tracking Research (pp. 77–100). Springer International Publishing. 10.1007/978-3-319-02868-2_5

Born, R. T., & Tootell, R. B. H. (1992). Segregation of global and local motion processing in primate middle temporal visual area. Nature, 357(6378), 497–499. 10.1038/357497a0

Bushnell, B. N., Harding, P. J., Kosai, Y., & Pasupathy, A. (2011). Partial Occlusion Modulates Contour-Based Shape Encoding in Primate Area V4. The Journal of Neuroscience, 31(11), 4012–4024. 10.1523/JNEUROSCI.4766-10.2011

Caputo, G. (1998). Texture brightness filling-in. Vision Research, 38(6), 841–851. 10.1016/S0042-6989(97)00237-X

Cardin, V., Sherrington, R., Hemsworth, L., & Smith, A. T. (2012). Human V6: Functional Characterisation and Localisation. PLoS ONE, 7(10), e47685. 10.1371/journal.pone.0047685

Chavane, F., Perrinet, L. U., & Rankin, J. (2022). Revisiting horizontal connectivity rules in V1: From like-to-like towards like-to-all. Brain Structure and Function, 227(4), 1279– 1295. 10.1007/s00429-022-02455-4

Chen, S., Glasauer, S., Müller, H. J., & Conci, M. (2018). Surface filling-in and contour interpolation contribute independently to Kanizsa figure formation. Journal of Experimental Psychology: Human Perception and Performance, 44(9), 1399–1413. 10.1037/xhp0000540

Chen, S., Weidner, R., Zeng, H., Fink, G. R., Müller, H. J., & Conci, M. (2020). Tracking the completion of parts into whole objects: Retinotopic activation in response to illusory figures in the lateral occipital complex. NeuroImage, 207, 116426. 10.1016/j.neuroimage.2019.116426

Chen, S., Weidner, R., Zeng, H., Fink, G. R., Müller, H. J., & Conci, M. (2021). Feedback from lateral occipital cortex to V1/V2 triggers object completion: Evidence from functional magnetic resonance imaging and dynamic causal modeling. Human Brain Mapping, 42(17), 5581–5594. 10.1002/hbm.25637

Churchland, A. K., Huang, X., & Lisberger, S. G. (2007). Responses of Neurons in the Medial Superior Temporal Visual Area to Apparent Motion Stimuli in Macaque Monkeys. Journal of Neurophysiology, 97(1), 272–282. 10.1152/jn.00941.2005

Davey, M. P., Maddess, T., & Srinivasan, M. V. (1998). The spatiotemporal properties of the Craik–O’Brien–Cornsweet effect are consistent with ‘filling-in’. Vision Research, 38(13), 2037–2046. 10.1016/S0042-6989(97)00329-5

De Weerd, P., Desimone, R., & Ungerleider, L. G. (1998). Perceptual filling-in: A parametric study. Vision Research, 38(18), 2721–2734. 10.1016/S0042-6989(97)00432-X

De Weerd, P., Gattass, R., Desimone, R., & Ungerleider, L. G. (1995). Responses of cells in monkey visual cortex during perceptual filling-in of an artificial scotoma. Nature, 377(6551), 731–734. Scopus. 10.1038/377731a0

Dennett, D. C. (1992). ‘Filling in’ versus finding out: A ubiquitous confusion in cognitive science. In H. L. Pick, P. W. Van Den Broek, & D. C. Knill (Eds), Cognition: Conceptual and methodological issues. (pp. 33–49). American Psychological Association. 10.1037/10564-002

Devinck, F., & Knoblauch, K. (2019). Central mechanisms of perceptual filling-in. Current Opinion in Behavioral Sciences, 30, 135–140. 10.1016/j.cobeha.2019.08.003

Engbert, R., & Kliegl, R. (2003). Microsaccades uncover the orientation of covert attention. Vision Research, 43(9), 1035–1045. 10.1016/S0042-6989(03)00084-1

Fan, R. H., Liu, S., DeAngelis, G. C., & Angelaki, D. E. (2015). Heading Tuning in Macaque Area V6. The Journal of Neuroscience, 35(50), 16303–16314. 10.1523/JNEUROSCI.2903-15.2015

Faul, F., Erdfelder, E., Lang, A.-G., & Buchner, A. (2007). G*Power 3: A flexible statistical power analysis program for the social, behavioral, and biomedical sciences. Behavior Research Methods, 39(2), 175–191. 10.3758/BF03193146

Felleman, D. J., & Van Essen, D. C. (1991). Distributed hierarchical processing in the primate cerebral cortex. Cerebral Cortex, 1(1), 1–1. 10.1093/cercor/1.1.1-a

Franken, T. P., & Reynolds, J. H. (2021). Columnar processing of border ownership in primate visual cortex. eLife, 10, e72573. 10.7554/eLife.72573

Garcia, J. O., Pyles, J. A., & Grossman, E. D. (2012). Stimulus complexity modulates contrast response functions in the human middle temporal area (hMT+). Brain Research, 1466, 56–69. 10.1016/j.brainres.2012.05.034

Gerrits, H. J. M., De Haan, B., & Vendrik, A. J. H. (1966). Experiments with retinal stabilized images. Relations between the observations and neural data. Vision Research, 6(7– 8), 427–440. 10.1016/0042-6989(66)90051-4

Gerrits, H. J. M., & Vendrik, A. J. H. (1970). Simultaneous contrast, filling-in process and information processing in man’s visual system. Experimental Brain Research, 11(4), 411–430. Scopus. 10.1007/BF00237914

Gilbert, C., & Wiesel, T. (1989). Columnar specificity of intrinsic horizontal and corticocortical connections in cat visual cortex. The Journal of Neuroscience, 9(7), 2432–2442. 10.1523/JNEUROSCI.09-07-02432.1989

Goebel, R., Khorram-Sefat, D., Muckli, L., Hacker, H., & Singer, W. (1998). The constructive nature of vision: Direct evidence from functional magnetic resonance imaging studies of apparent motion and motion imagery. European Journal of Neuroscience, 10(5), 1563–1573. 10.1046/j.1460-9568.1998.00181.x

Gove, A., Grossberg, S., & Mingolla, E. (1995). Brightness perception, illusory contours, and corticogeniculate feedback. Visual Neuroscience, 12(6), 1027–1052. 10.1017/S0952523800006702

Grèzes, J., Fonlupt, P., Bertenthal, B., Delon-Martin, C., Segebarth, C., & Decety, J. (2001). Does Perception of Biological Motion Rely on Specific Brain Regions? NeuroImage, 13(5), 775–785. 10.1006/nimg.2000.0740

Grossberg, S., & Hong, S. (2006). A neural model of surface perception: Lightness, anchoring, and filling-in. Spatial Vision, 19(2–4), 263–321. 10.1163/156856806776923399

Grossberg, S., & Mingolla, E. (1985). Neural dynamics of perceptual grouping: Textures, boundaries, and emergent segmentations. Perception & Psychophysics, 38(2), 141–171. 10.3758/BF03198851

Grossberg, S., & Pessoa, L. (1998). Texture segregation, surface representation and figure– ground separation. Vision Research, 38(17), 2657–2684. 10.1016/S0042-6989(97)00180-6

Hsieh, P., & Tse, P. U. (2010). “Brain-reading” of perceived colors reveals a feature mixing mechanism underlying perceptual filling-in in cortical area V1. Human Brain Mapping, 31(9), 1395–1407. 10.1002/hbm.20946

Huang, X., & Paradiso, M. A. (2008). V1 response timing and surface filling-in. In Journal of Neurophysiology (Vol. 100, Issue 1, pp. 539–547). 10.1152/jn.00997.2007

Jeffreys, H. (1998). Theory of probability (3rd ed). Clarendon Press; Oxford University Press.

Koiso, K., Razafindrahaba, A., Van De Ven, V., De Martino, F., Roberts, M. J., & De Weerd, P. (2025). Unveiling early visual cortical mechanisms in perceptual filling-in: A parametric study of eccentricity and movement dependence. Neuroscience. 10.1101/2025.11.11.687787

Komatsu, H. (2006). The neural mechanisms of perceptual filling-in. Nature Reviews Neuroscience, 7(3), 220–231. 10.1038/nrn1869

Komatsu, H., Kinoshita, M., & Murakami, I. (2000). Neural Responses in the Retinotopic Representation of the Blind Spot in the Macaque V1 to Stimuli for Perceptual Filling-In. The Journal of Neuroscience, 20(24), 9310–9319. 10.1523/JNEUROSCI.20-24-09310.2000

Krauskopf, J. (1963). Effect of Retinal Image Stabilization on the Appearance of Heterochromatic Targets*. Journal of the Optical Society of America, 53(6), 741. 10.1364/JOSA.53.000741

Lamme. (1995). The neurophysiology of figure-ground segregation in primary visual cortex. The Journal of Neuroscience, 15(2), 1605–1615. 10.1523/JNEUROSCI.15-02-01605.1995

Lamme. (1999). Separate Processing Dynamics for Texture Elements, Boundaries and Surfaces in Primary Visual Cortex of the Macaque Monkey. Cerebral Cortex, 9(4), 406–413. 10.1093/cercor/9.4.406

Lamme, Supèr, H., & Spekreijse, H. (1998). Feedforward, horizontal, and feedback processing in the visual cortex. Current Opinion in Neurobiology, 8(4), 529–535. 10.1016/S0959-4388(98)80042-1

Lerner, Y., Hendler, T., & Malach, R. (2002). Object-completion Effects in the Human Lateral Occipital Complex. Cerebral Cortex, 12(2), 163–177. 10.1093/cercor/12.2.163

Liu, T., & Cooper, L. A. (2003). Explicit and implicit memory for rotating objects. Journal of Experimental Psychology: Learning, Memory, and Cognition, 29(4), 554–562. 10.1037/0278-7393.29.4.554

Liu, T., Slotnick, S. D., & Yantis, S. (2004). Human MT+ mediates perceptual filling-in during apparent motion. NeuroImage, 21(4), 1772–1780. 10.1016/j.neuroimage.2003.12.025

Marcar, V. L., Raiguel, S. E., Xiao, D., & Orban, G. A. (2000). Processing of Kinetically Defined Boundaries in Areas V1 and V2 of the Macaque Monkey. Journal of Neurophysiology, 84(6), 2786–2798. 10.1152/jn.2000.84.6.2786

Marcar, V. L., Xiao, D. K., Raiguel, S. E., Maes, H., & Orban, G. A. (1995). Processing of kinetically defined boundaries in the cortical motion area MT of the macaque monkey. Journal of Neurophysiology, 74(3), 1258–1270. 10.1152/jn.1995.74.3.1258

Marois, R., Leung, H.-C., & Gore, J. C. (2000). A Stimulus-Driven Approach to Object Identity and Location Processing in the Human Brain. Neuron, 25(3), 717–728. 10.1016/S0896-6273(00)81073-9

Marquardt, I., De Weerd, P., Schneider, M., Gulban, O. F., Ivanov, D., Wang, Y., & Uludağ, K. (2020). Feedback contribution to surface motion perception in the human early visual cortex. eLife, 9, e50933. 10.7554/eLife.50933

Martinez-Conde, S., Macknik, S. L., Troncoso, X. G., & Dyar, T. A. (2006). Microsaccades Counteract Visual Fading during Fixation. Neuron, 49(2), 297–305. 10.1016/j.neuron.2005.11.033

McCamy, M. B., Otero-Millan, J., Macknik, S. L., Yang, Y., Troncoso, X. G., Baer, S. M., Crook, S. M., & Martinez-Conde, S. (2012). Microsaccadic Efficacy and Contribution to Foveal and Peripheral Vision. Journal of Neuroscience, 32(27), 9194–9204. 10.1523/JNEUROSCI.0515-12.2012

Mendola, J. D., Conner, I. P., Sharma, S., Bahekar, A., & Lemieux, S. (2006). fMRI Measures of Perceptual Filling-in in the Human Visual Cortex. Journal of Cognitive Neuroscience, 18(3), 363–375. 10.1162/jocn.2006.18.3.363

Mendola, J. D., Dale, A. M., Fischl, B., Liu, A. K., & Tootell, R. B. H. (1999). The Representation of Illusory and Real Contours in Human Cortical Visual Areas Revealed by Functional Magnetic Resonance Imaging. The Journal of Neuroscience, 19(19), 8560–8572. 10.1523/JNEUROSCI.19-19-08560.1999

Meng, M., Remus, D. A., & Tong, F. (2005). Filling-in of visual phantoms in the human brain. Nature Neuroscience, 8(9), 1248–1254. 10.1038/nn1518

Merigan, W. H. (1996). Basic visual capacities and shape discrimination after lesions of extrastriate area V4 in macaques. Visual Neuroscience, 13(1), 51–60. 10.1017/S0952523800007124

Mikami, A. (1991). Direction Selective Neurons Respond to Short-Range and Long-Range Apparent Motion Stimuli in Macaque Visual Area MT. International Journal of Neuroscience, 61(1–2), 101–112. 10.3109/00207459108986278

Mikami, A., Newsome, W. T., & Wurtz, R. H. (1986). Motion selectivity in macaque visual cortex. II. Spatiotemporal range of directional interactions in MT and V1. Journal of Neurophysiology, 55(6), 1328–1339. 10.1152/jn.1986.55.6.1328

Mishkin, M., Ungerleider, L. G., & Macko, K. A. (1983). Object vision and spatial vision: Two cortical pathways. Trends in Neurosciences, 6, 414–417. 10.1016/0166-2236(83)90190-X

Muckli, L. (2002). Integration of Multiple Motion Vectors Over Space: An fMRI Study of Transparent Motion Perception. NeuroImage, 16(4), 843–856. 10.1006/nimg.2002.1085

Muckli, L., Kohler, A., Kriegeskorte, N., & Singer, W. (2005). Primary Visual Cortex Activity along the Apparent-Motion Trace Reflects Illusory Perception. PLoS Biology, 3(8), e265. 10.1371/journal.pbio.0030265

Muckli, L., Kriegeskorte, N., Lanfermann, H., Zanella, F. E., Singer, W., & Goebel, R. (2002). Apparent Motion: Event-Related Functional Magnetic Resonance Imaging of Perceptual Switches and States. The Journal of Neuroscience, 22(9), RC219–RC219. 10.1523/JNEUROSCI.22-09-j0003.2002

Mysore, S. G., Vogels, R., Raiguel, S. E., & Orban, G. A. (2006). Processing of Kinetic Boundaries in Macaque V4. Journal of Neurophysiology, 95(3), 1864–1880. 10.1152/jn.00627.2005

Newsome, Mikami A., & Wurtz, R. H. (1986). Motion selectivity in macaque visual cortex. III. Psychophysics and physiology of apparent motion. Journal of Neurophysiology, 55(6), 1340–1351. 10.1152/jn.1986.55.6.1340

Pack, C. C., Hunter, J. N., & Born, R. T. (2005). Contrast Dependence of Suppressive Influences in Cortical Area MT of Alert Macaque. Journal of Neurophysiology, 93(3), 1809–1815. 10.1152/jn.00629.2004

Pak, A., Ryu, E., Li, C., & Chubykin, A. A. (2020). Top-Down Feedback Controls the Cortical Representation of Illusory Contours in Mouse Primary Visual Cortex. The Journal of Neuroscience, 40(3), 648–660. 10.1523/JNEUROSCI.1998-19.2019

Pessoa, L., Mingolla, E., & Neumann, H. (1995). A Contrast- and Luminance-driven Multiscale Network Model of Brightness Perception. Vision Research, 35(15), 2201– 2223. 10.1016/0042-6989(94)00313-0

Pitzalis, S., Fattori, P., & Galletti, C. (2013). The functional role of the medial motion area V6. Frontiers in Behavioral Neuroscience, 6. 10.3389/fnbeh.2012.00091

Ramachandran, V. S., & Gregory, R. L. (1991). Perceptual filling in of artificially induced scotomas in human vision. Nature, 350(6320), 699–702. 10.1038/350699a0

Rao, R. P. N., & Ballard, D. H. (1999). Predictive coding in the visual cortex: A functional interpretation of some extra-classical receptive-field effects. Nature Neuroscience, 2(1), 79–87. 10.1038/4580

Razafindrahaba, A., Koiso, K., Van De Ven, V., De Martino, F., De Weerd, P., & Roberts, M. J. (2026). Stimulus dependent modulation of perceptual filling-in is predicted by the properties of early visual cortex. Neuroscience. 10.64898/2026.07.01.730966

Rees, G., Frith, C. D., & Lavie, N. (1997). Modulating Irrelevant Motion Perception by Varying Attentional Load in an Unrelated Task. Science, 278(5343), 1616–1619. 10.1126/science.278.5343.1616

Roelfsema, P. R., Lamme, Spekreijse, H., & Bosch, H. (2002). Figure—Ground Segregation in a Recurrent Network Architecture. Journal of Cognitive Neuroscience, 14(4), 525–537. 10.1162/08989290260045756

Sakaguchi, Y. (2001). Target/surround asymmetry in perceptual filling-in. Vision Research, 41(16), 2065–2077. 10.1016/S0042-6989(01)00095-5

Sasaki, Y., & Watanabe, T. (2004). The primary visual cortex fills in color. Proceedings of the National Academy of Sciences, 101(52), 18251–18256. 10.1073/pnas.0406293102

Shimojo, S., Kamitani, Y., & Nishida, S. (2001). Afterimage of Perceptually Filled-in Surface. Science, 293(5535), 1677–1680. 10.1126/science.1060161

Spillmann, L., & De Weerd, P. (2003). Mechanisms of surface completion: Perceptual filling-in of texture. Filling-in: From Perceptual Completion to Cortical Reorganization, 81–105.

Spillmann, L., & Kurtenbach, A. (1992). Dynamic noise backgrounds facilitate target fading. Vision Research, 32(10), 1941–1946. 10.1016/0042-6989(92)90053-L

Stanley, D. A., & Rubin, N. (2003). fMRI Activation in Response to Illusory Contours and Salient Regions in the Human Lateral Occipital Complex. Neuron, 37(2), 323–331. 10.1016/S0896-6273(02)01148-0

Stone, J. V. (1999). Object recognition: View-specificity and motion-specificity. Vision Research, 39(24), 4032–4044. 10.1016/S0042-6989(99)00123-6

Supèr, H., & Lamme. (2007). Altered figure-ground perception in monkeys with an extra-striate lesion. Neuropsychologia, 45(14), 3329–3334. 10.1016/j.neuropsychologia.2007.07.001

Tang, H., Buia, C., Madhavan, R., Crone, N. E., Madsen, J. R., Anderson, W. S., & Kreiman, G. (2014). Spatiotemporal Dynamics Underlying Object Completion in Human Ventral Visual Cortex. Neuron, 83(3), 736–748. 10.1016/j.neuron.2014.06.017

Troncoso, X. G., Macknik, S. L., & Martinez-Conde, S. (2008). Microsaccades counteract perceptual filling-in. Journal of Vision, 8(14), 15–15. 10.1167/8.14.15

Troxler, D. (1804). Ueber das Verschwinden gegebener Gegenstande innerhalb unseres Gesichtskreises. Ophthalmologische Bibliothek, 2, 1–119.

Ungerleider, L. G., & Haxby, J. V. (1994). ‘What’ and ‘where’ in the human brain. Current Opinion in Neurobiology, 4(2), 157–165. 10.1016/0959-4388(94)90066-3

Vaina, L. M., Solomon, J., Chowdhury, S., Sinha, P., & Belliveau, J. W. (2001). Functional neuroanatomy of biological motion perception in humans. Proceedings of the National Academy of Sciences, 98(20), 11656–11661. 10.1073/pnas.191374198

Van Doorn, J., Ly, A., Marsman, M., & Wagenmakers, E.-J. (2020). Bayesian rank-based hypothesis testing for the rank sum test, the signed rank test, and Spearman’s ρ. Journal of Applied Statistics, 47(16), 2984–3006. 10.1080/02664763.2019.1709053

Van Essen, D. C., Anderson, C. H., & Felleman, D. J. (1992). Information Processing in the Primate Visual System: An Integrated Systems Perspective. Science, 255(5043), 419–423. 10.1126/science.1734518

Walls, G. L. (1954). THE FILLING-IN PROCESS. Optometry and Vision Science, 31(7), 329–341.

Weil, R. S., Kilner, J. M., Haynes, J. D., & Rees, G. (2007). Neural correlates of perceptual filling-in of an artificial scotoma in humans. Proceedings of the National Academy of Sciences, 104(12), 5211–5216. 10.1073/pnas.0609294104

Wokke, M. E., Scholte, H. S., & Lamme, V. A. F. (2014). Opposing Dorsal/Ventral Stream Dynamics during Figure-ground Segregation. Journal of Cognitive Neuroscience, 26(2), 365–379. 10.1162/jocn_a_00497

Wokke, M. E., Vandenbroucke, A. R. E., Scholte, H. S., & Lamme, V. A. F. (2012). Confuse Your Illusion: Feedback to Early Visual Cortex Contributes to Perceptual Completion. Psychological Science, 24(1), 63–71. 10.1177/0956797612449175

Yantis, S., & Nakama, T. (1998). Visual interactions in the path of apparent motion. Nature Neuroscience, 1(6), 508–512. 10.1038/2226

Zhaoping, L. (2005). The Primary Visual Cortex Creates a Bottom-up Saliency Map. In Neurobiology of Attention (pp. 570–575). Elsevier. 10.1016/B978-012375731-9/50097-5

Zhou, H., Friedman, H. S., & Von Der Heydt, R. (2000). Coding of Border Ownership in Monkey Visual Cortex. The Journal of Neuroscience, 20(17), 6594–6611. 10.1523/JNEUROSCI.20-17-06594.2000

Zipser, K., Lamme, V. A. F., & Schiller, P. H. (1996). Contextual Modulation in Primary Visual Cortex. The Journal of Neuroscience, 16(22), 7376–7389. 10.1523/JNEUROSCI.16-22-07376.1996

